# SCAMPI: Single-cell Analysis Methods Presented Interactively enable abstraction for improved conceptual understanding of single-cell transcriptomics

**DOI:** 10.64898/2026.12.06.771570

**Authors:** Andrew McCluskey, Robert Brewer, Thomas D. Otto

## Abstract

1

**Background:** Teaching data analysis is often complicated by the need to simultaneously teach both complex data science concepts in addition to core skills like programming and using the terminal. Hyperparameter selection, the correct order of operations, and appropriate methods for a given dataset can all be overlooked by students when they struggle with the technical application of the methods. Especially in single-cell transcriptomics, a technology that transformed our understanding of biology, it is critical to understand the utility and drawbacks of a method instead of struggling with technical syntax.

**Results:** We created SCAMPI, a web application based on Scanpy which is freely available for academic use. In several scenarios from filtering to integration and differential expression, SCAMPI allows students to explore the analysis of single-cell transcriptomics (in tandem with live or recorded lectures) without the cognitive load of also learning to code, which we recommend is introduced in subsequent lessons. Students reported that using SCAMPI was “fun” and that it enhanced their understanding of the core concepts of single-cell analysis, compared to not just before the lecture, but also to after the lecture but before the activity introducing SCAMPI. It is available via https://scampi.bio.

**Conclusions:** The SCAMPI web application is a valuable addition to courses teaching single-cell data analysis, allowing students to explore ideas instead of being hamstrung by syntax errors. Over 500 students have used SCAMPI.

## 2 Introduction

Single-cell RNA-sequencing (scRNA-seq) has driven tremendous advances in our understanding of biology; it has revolutionised research into diseases such as COVID-19 [2], malaria [3], and rheumatoid arthritis [4]. As these methods become increasingly widespread, it will be important to include the subject in the school and university curriculum. Especially with “big data”, future generations should have the skills to quality control data, perform dimension reduction and clustering, and reflect on how to visualise the data, enabling the understanding to critically evaluate research which uses scRNA-seq technologies. This is reflected in the addition of bioinformatics courses to many undergraduate programs; for example the single-cell transcription of immunology module at the University of Glasgow. However, the integration of bioinformatics into undergraduate-level life science courses has been stymied by a number of barriers, including a lack prerequisite skills in students, and a lack of technical resources [5]. Students have also expressed a degree of intimidation at being introduced to programming [6], a sentiment that reflects our own experiences talking to pupils and students. Under 30% of computer and information science bachelors degrees in computing were awarded to women in 2021 whereas this figure was over 70% for biological and biomedical sciences; in contrast to many science, technology, engineering and maths (STEM) subjects, life science courses at university level achieved gender parity as long ago as the 1990s [7]. In stark contrast to this, anxiety towards learning programming in biology disproportionately affects women [8]. The under-representation of women in authorship positions in computational biology papers [9] may represent the long-term consequences of this disparity. There is a need for tools which help overcome these barriers, and meet the needs of learners where they are.

The analysis of scRNA-seq data is intricate and nuanced. In particular: parameter selection, machine learning methods, applying methods to the correct count matrix (raw, normalised, scaled), dimension reduction, and the iterative nature of identifying robust cell type annotations [10]. In addition to these considerations, generally these steps must be performed by writing computer code, which students may be unfamiliar with. The two most common packages for scRNA-seq analyses are Scanpy [11] in Python and Seurat in R[12], though there are other options, including CellScopes.jl [13] for analysis in the Julia programming language. In our experience, students struggle to understand that in parts of scRNA-seq analysis there is no “perfect” pipeline. Analysis for almost every dataset will be different, and requires different considerations; to perform this “fine-tuning,” the impact of different parameterisations must be understood to be applied. For example, in the quality control step, stressed and dying cells are usually identified and ignored by setting a cut-off for the maximum proportion of reads for a cell being from mitochondrial genes. However, in some cancers this step can obscure important biology, so should be performed with different cut-offs (if performed at all) [14].

When teaching the analysis of scRNA-sequencing data, our priorities are to ensure students understand the concepts, can apply them, and be critical evaluators of analysis that others have performed. In particular, making informed choices on parameters which may affect downstream processing is important; this includes setting the cut-offs at the quality control stage, and selecting the number of PCA dimensions and resolution for clustering. It is also important to explain the order of operations, and why each step is important for analysis. Understanding each step makes it possible for students to understand when a particular step must be adapted (or skipped altogether) for a given dataset, or whether additional steps are appropriate. Of course, we are not positing that students need to be experts in the foundations of each step, only that they must have an intuition for how and when to use them. A common misconception in scRNA-seq analyses is that Uniform Manifold and Projections (UMAPs) can be interpreted linearly (i.e., that a pair of cells with a shorter UMAP distance must necessarily be more similar than cells with a larger UMAP distance): whilst an instinctive response to a plot like this, this is not the case, and can lead to bias or incorrect conclusions [15].

Experience and iteration are important parts of learning. Kolb’s experiential learning cycle focusses on 4 core stages: experience, reflect, conceptualise, and experiment [16]. Cognitive load theory talks about the limits of working memory (where new information must be processed before becoming learned knowledge). If too many independent concepts are introduced at once, working memory becomes overloaded resulting in poorer learning outcomes [17]. Encouraging learning through experiential cycles and minimising the risk of cognitive overload can aid in the design of lessons and workshops; for example by the gradual introduction of new concepts, reinforced by multiple iterations as the new ideas build on top of what has been learnt already. In scRNA-seq analysis, this could be reflected by starting with single-sample datasets, then introducing multiple-sample integration, visualisation and finally moving on to between-condition differential expression analysis. This iteration allows students to experience the analysis steps themselves, in addition to building and reflecting on their internal schemas of the pipeline, whilst limiting excessive element interactivity that can lead to overload. Both the Scanpy and Seurat tutorial exercises could be applied to a course this way, but still expect pre-existing knowledge of programming, and to an extent, scRNA-seq.

A variety of interactive data analysis tools that can process scRNA-seq data exist. The most widely recognised of these is GALAXY, a platform offers a graphical user interface (GUI) to perform analysis of various kinds, importantly recording operations to ensure reproducibility [18]. The Galaxy Training Network also includes dedicated scRNA-seq training through MIGHTS [19], which also takes the approach of first teaching core concepts in a “button-based” environment, before moving on to programming for additional analysis flexibility. Other less flexible options, which focus on scRNA-seq analysis include ICARUS [20] and SC1 [21]. SinglePointRNA [22] makes a strong effort to provide information to novice users, but was not explicitly evaluated by novices, and does not appear to be available online, instead requiring potential students to manually deploy the application which may represent a barrier to entry for novices. Cellview [23] and CELLxGENE [24] enable exploration of processed scRNA-seq data and enable some downstream investigation, but presuppose that the data has already been mostly analysed. These tools are all capable of running some or all of the scRNA-seq analysis pipeline, usually on uploaded files (which should not be done lightly when handling human data), and they all require a degree of pre-existing knowledge; furthermore, several of these tools require substantial set-up time (whether configuring the workflow or uploading the files), adding an additional barrier to use in learning environments.

Now, instead of having students copy swathes of code from lecture notes into a notebook and executing it without understanding what it does or why it is done, we wanted to provide a codeless option with no installation requirement to our students: focus on gradually building up concepts first, before finally moving on to their implementation in code to limit the risk of cognitive overload. Students should be able to experience the results of the analysis first-hand instead of being fed mocked outputs, and be able to undergo learning experience cycles rapidly to better understand what works and what does not. This intermediate option should bridge the gap between guidelines for writing code and completely visual pipelines. As an analogy, performing scRNA-seq analysis is like driving a car – one does not need to understand everything “under the hood” (i.e., the engine, clutch and so on), but understanding the rules of driving, for example that the accelerator pedal increases speed and the brake reduces it, and when to do so, is crucial. In this way we can empower students to become independent and critical data scientists. Since we could not find any platforms which met these requirements, we developed a scRNA-seq learning platform: Single-cell Analysis Methods Presented Interactively, or “SCAMPI”.

## 3 Results

### 3.1 Web Application

To improve the teaching of our single-cell analysis courses, we developed a web application that provides a graphical user interface (GUI) to examples of scRNA-seq data analysis (Figure 2). To allow self study, we generated an entry page (https://scampi.bio) that has background videos, and a downloadable document which includes exercises. However, we will focus on experience in face-to-face teaching. We use students here in the broadest sense, and include in the term all people who have attended our courses to learn scRNA-seq analysis: undergraduate, masters and PhD students, as well as postdoctoral researchers. The application has a single window, with 3 main elements. From left to right, the first is the block library; a list of possible analysis steps alongside help text, that can be added to the second panel, the canvas. Blocks whose pre-requisites have not been met cannot be added, and a message is shown to explain which block must precede it (see Figure 3). The canvas contains the currently designed pipeline. Once a block has been added to the canvas, parameters for that step can be adjusted; for example, to set quality control cut-offs. Each parameter has help text available to explain the impact of changing it. Finally, after starting the pipeline, results will appear (block-by-block, as each completes), in the “outputs” panel. The results of each pipeline step are shared, including where relevant: information about how the number of cells under analysis has changed, plots (for example PCA or UMAP embeddings), or downloads of lists of genes (for example differentially expressed genes).

**Figure 1:**
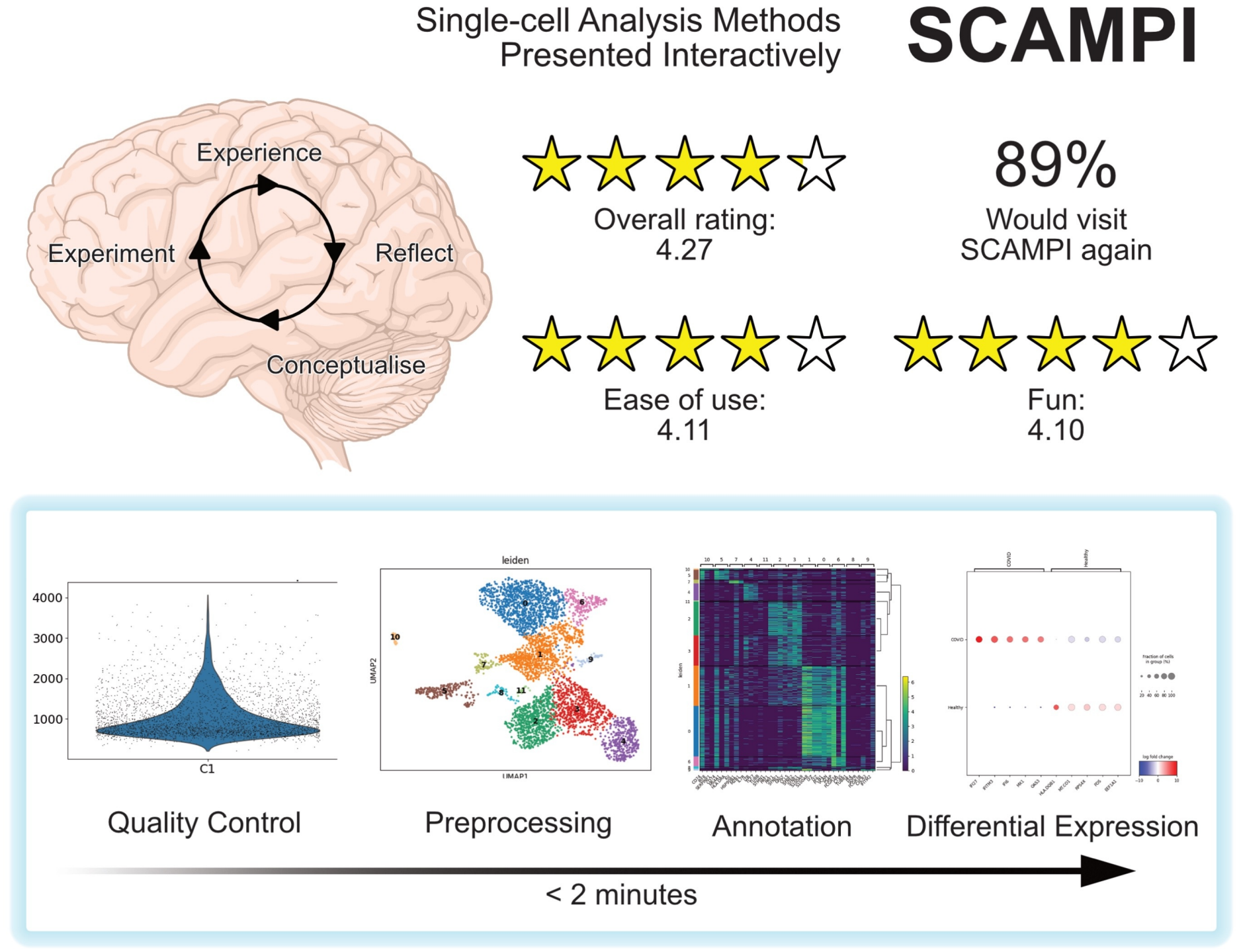
Graphical Abstract. The Observe, interpret, adjust cycle is important for learning. Student feedback on SCAMPI. SCAMPI runs the scRNA-seq pipeline in less than 2 minutes, including quality control, preprocessing, annotation and differential expression steps. Some illustrations courtesy of NIH BioArt [1]

**Figure 2:**
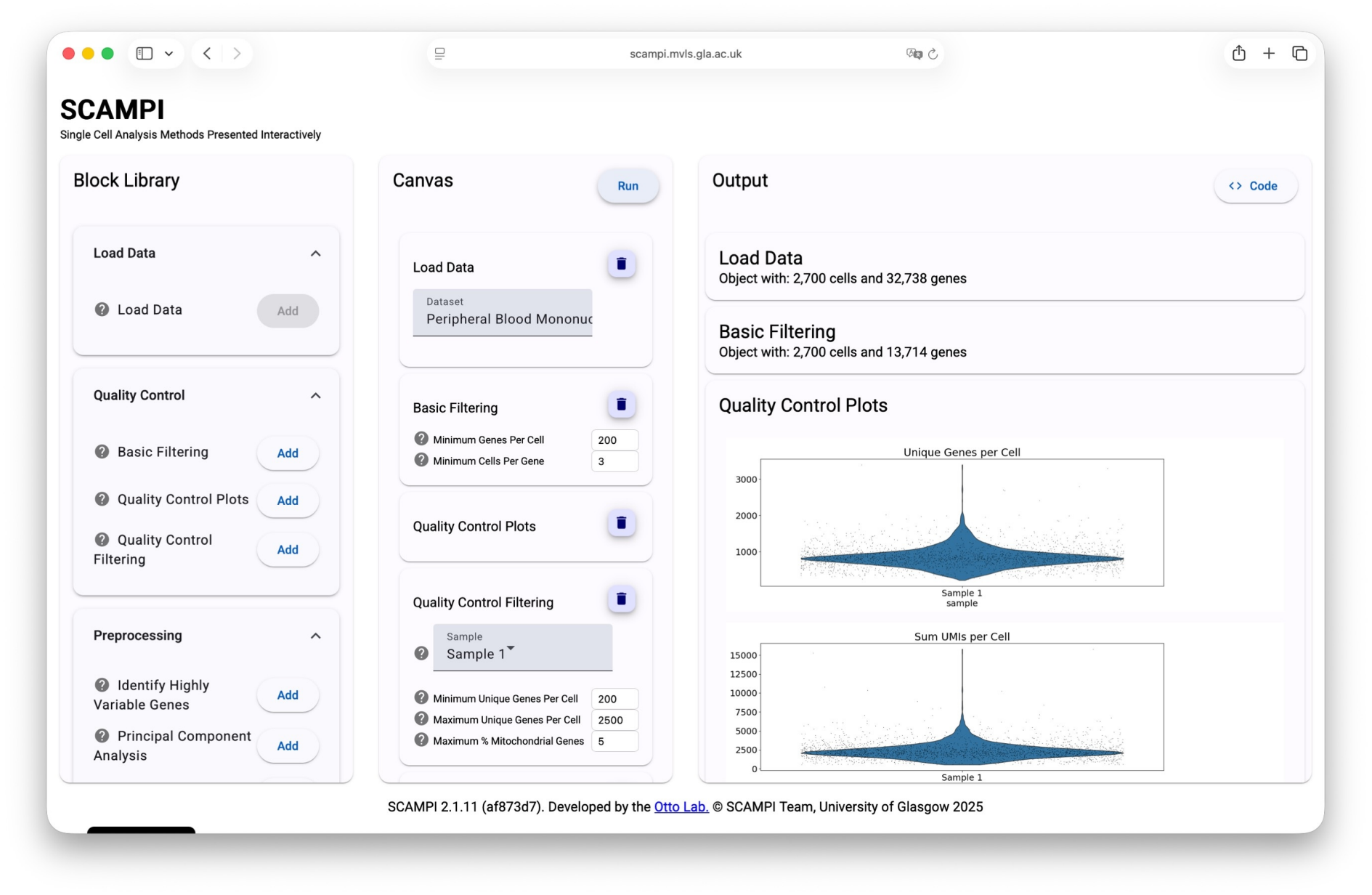
Single-cell Methods Presented Interactively user interface. The main page of SCAMPI. Includes the block library, canvas and output panels, and the start of an analysis pipeline.

**Figure 3:**
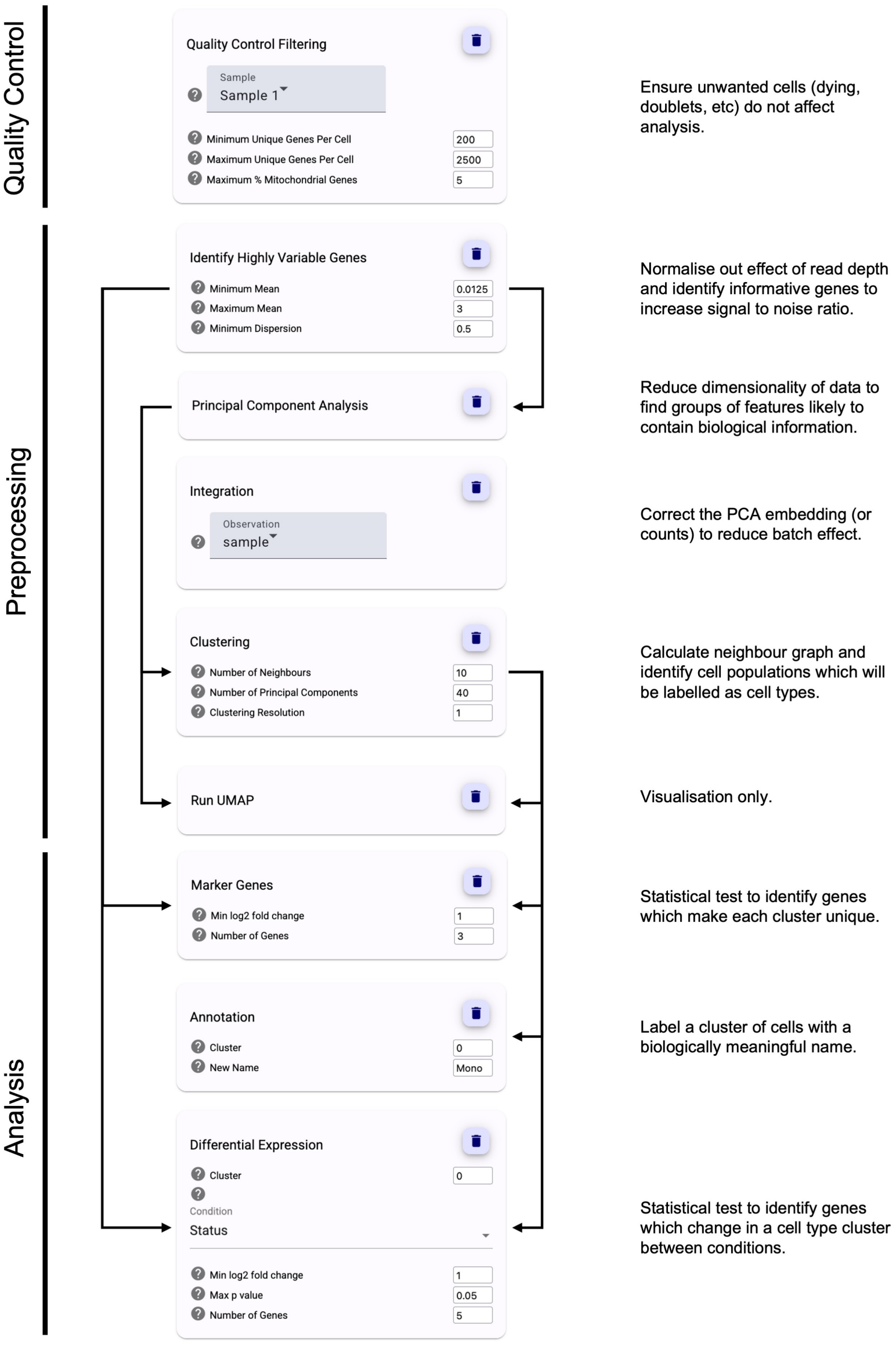
Key steps in the scRNA-seq pipeline implemented in SCAMPI. A list of the blocks provided by SCAMPI, and their purpose within the workflow. Blocks which are prerequisites for other blocks are shown by arrows connecting the dependent block to the required block. Excludes blocks which permit visualisations to be rendered in the interest of space.

Parameter selection, as a critical task in scRNA-seq data analysis, is particularly important. We provide short help text to inform students what the effect of changing parameters may be, but we have found that asking students to actively consider them in an exercise is useful (see section “Dataset Exercise Examples” for details).

SCAMPI makes the full results of analysis available for download, which can be useful for further downstream analysis. Students with a biology focus, for example, may become more engaged when they can relate the biology behind the data more closely to their pre-existing knowledge. In particular, this helps students understand how scRNA-seq can be applied to their specific areas of interest.

SCAMPI dynamically calculates the code required to run the pipeline a student has created. This can be used as a starting point for further analyses in Python. By indicating which block is responsible for which lines of code, the student can relate the overall steps to the corresponding code.

We have used a reproducible conda environment so that the packages and their versions that are used to build SCAMPI are consistent. We have ensured that SCAMPI is easy to deploy, provided in a configurable docker container (we use this to deploy to an internal test server before finalising releases). Using docker also makes the application very easy to scale, a simple configuration change allows changes to memory and processor usage. Whilst we intend to maintain the live version of SCAMPI, this means that other users can deploy their own versions if they require customised blocks or do not want to rely on our server for resources. SCAMPI can also be run on personal computers for local development.

We provide several datasets, which emphasise different principles of analysing scRNA-seq data, ranging from the core pipeline, to multiple sample-integration and comparisons. SCAMPI has been developed and tested over 3 years, featuring in over 15 courses and supporting hundreds of students. The SCAMPI server we provide uses a modest footprint of 12 cores and 40GB RAM, and is capable of supporting 20-30 students (or pairs of students) at a time.

### 3.2 Dataset Exercise Examples

The SCAMPI platform can be used in isolation, but we recommend that it is employed in conjunction with lectures and structured exercises for the best outcomes. We have a variety of datasets which emphasise different points (Table 1). In this section we will describe several exercises using SCAMPI we have found useful for teaching. In most cases, we will provide a 1-hour lecture to introduce the ideas, and then spend a further 45-60 minutes using SCAMPI, although this can be adapted to the target audience and intended level of understanding.

**Table 1:**
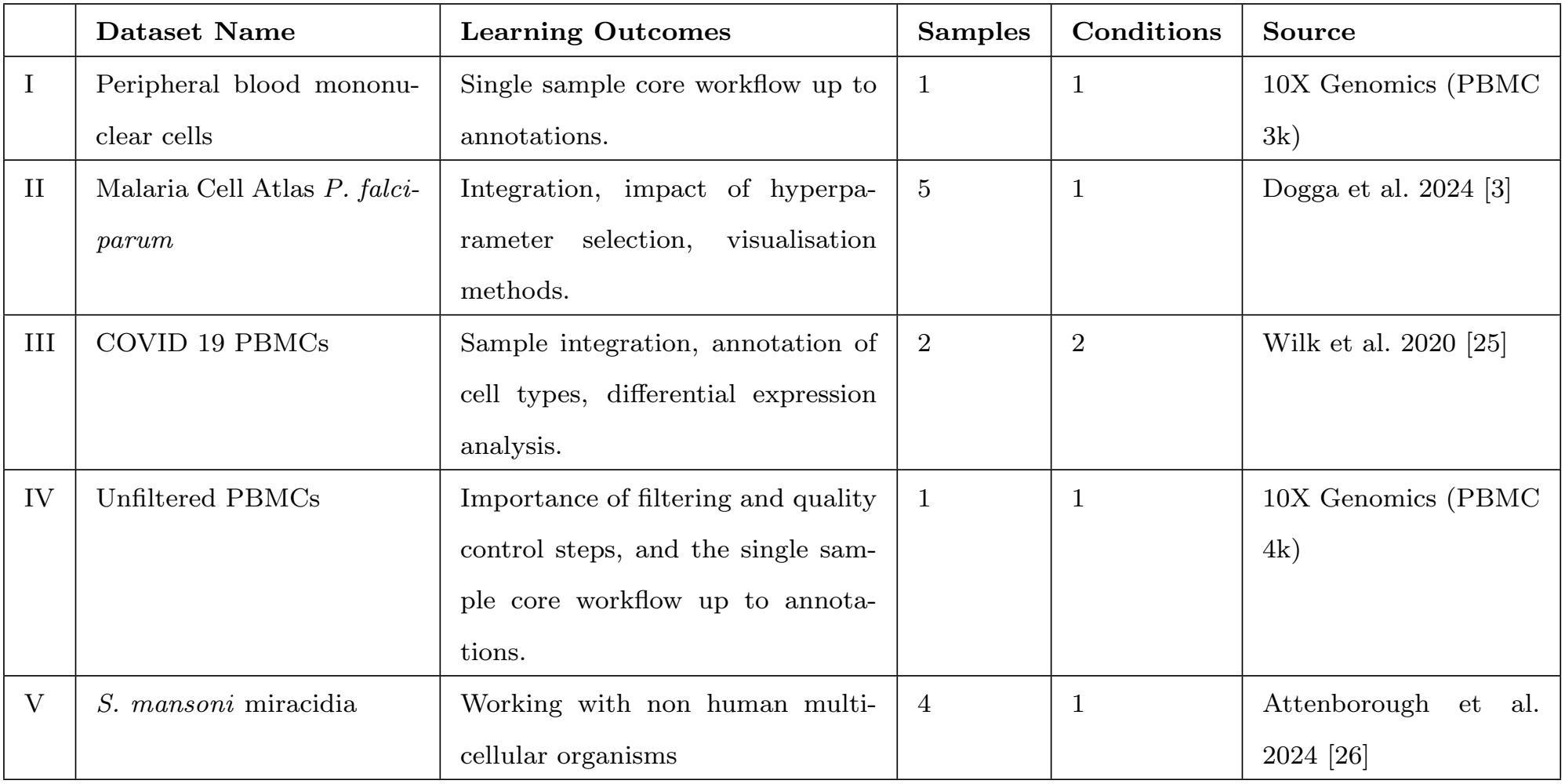
Datasets available in SCAMPI and possible learning outcomes. PBMC 3k and PBMC 4k are already established as the default in tutorials for Scanpy and Seurat.

#### 3.2.1 Understanding core parameters: Unfiltered PBMCs

We begin by giving a lecture on the scRNA-seq core pipeline, followed by a hands-on SCAMPI exercise where students analyse the “Unfiltered PBMC” dataset from 10X Genomics. (For the online version we also have a shorter version, for those that are more interested in a general overview). There are two objectives of this exercise: first, to emphasise the importance of filtering, and second, to give hands-on experience of the pipeline up to the generation of output graphs.

The PBMC4k dataset is an unfiltered count matrix; the initial 400,000 droplets reduces to 4502 cells with a minimum genes/cell of 50, or 2578 cells with a minimum genes/cell of 200. We ask students initially to explore different minimum cut-offs for genes per cell, and observe how the downstream visualisations (UMAP and *t* -SNE) change at different values. We also encourage students to consider the differences between PCA, *t* -SNE and UMAP projections of the data, and to experiment with different numbers of PCs considered for neighbourhood graph creation. As seen in Figure 4, parameter selection has a huge impact. In the left example, we did not perform quality control beyond a basic filtering step, and did not tune the number of PCs or resolution for clustering. The result is that we include a lot of low quality cells and doublets. These cells are then projected in the UMAP between clusters. When cells are filtered Figure 4 A-right, the number of cells drops from 4,502 to 2,338 and in the UMAP as expected, three large groups are seen - T/NK Cells (cluster 0/2, TRAC, NKG7), Monocytes (cluster 1/4, LYZ), B cells (cluster 3, CD74). Those marker genes are clearly visible in the heatmap, (C) while the in the unfiltered dataset, known bias such as MALAT1 (a marker of low-quality cells or a nuclear-fraction signal [27]) and mitochondrial gene MT-CO1. However, more important is that the noise cluster overshadows everything which makes the analysis far more challenging.

**Figure 4:**
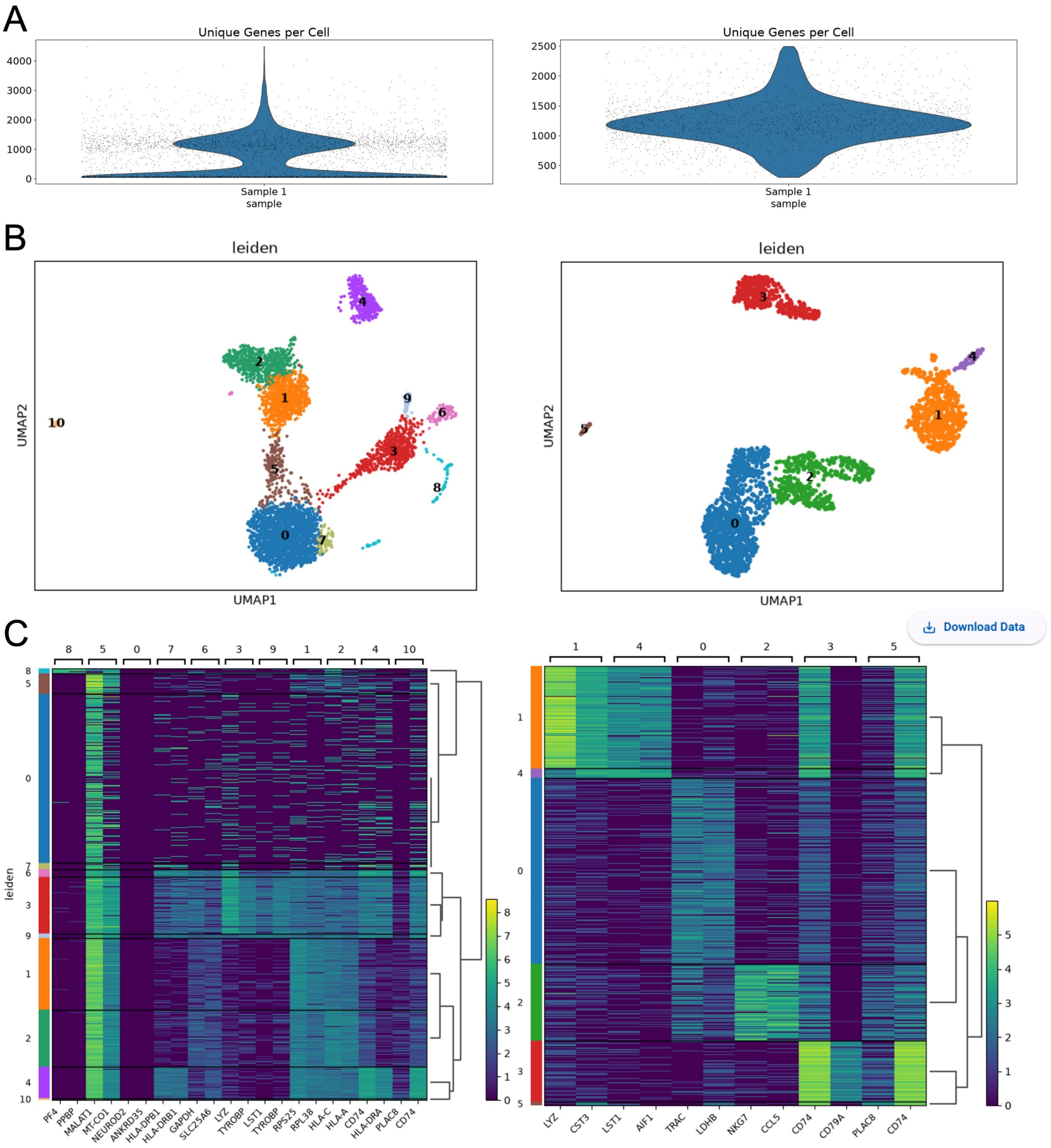
Effects of poor parameter selection in scRNA-seq analysis. For analysis without (left) and with (right) hyperparameter tuning (quality control completed, number of principal components and resolution tuned to the dataset instead of defaults), A: a violin plot showing the unique genes expressed per cell, B: A UMAP coloured by the Leiden clustering, and C: the resulting marker genes for each cluster. The full marker gene list can be downloaded for further analysis.

Finally, students annotate the cluster with the marker genes which we provide in the handout. Normally we ask students to form group of two, so they can discuss the result they are getting. They are given 15-30 minutes to run the pipeline before being asked to quickly present the results of the given parameters as well as what they think would be better (or to justify why they think the parameters do not need to be changed). This helps to a) exemplify how bad parameter selection can cause problems in downstream analysis, and b) identify students who may need additional assistance to understand these concepts.

#### 3.2.2 Integration and differential expression: COVID PBMCs

In the second exercise we want to bring in the concepts of comparing two conditions, understanding bad quality and the need for biological replicates. We motivate the class by saying that these were the first scRNA-seq data from COVID-19 and it shed light on the role of CD14^+^monocytes in COVID-19. We use data from two samples in the study, one from a patient of COVID, and another from a healthy control. In the exercise, we ask students to first run the pipeline as before (although with adapted parameters), without performing any integration (Figure 5, A). It becomes obvious that without integration, it is challenging to compare the two conditions. Next, we ask them to identify a population of CD14^+^monocytes, and to apply differential expression between the two conditions (Figure 5, B, C). The students can download the list of genes, and explore it. Finally, they are encouraged to use violin plots to compare the expression of DE genes between conditions and cell types. In the end we discuss that now the students have a list of genes differentially expressed that hold how CD14^+^monocyte change in COVID. We then highlight and discuss several drawbacks: first, why there are still mitochondrial genes, which could be due to choosing overly permissive quality control cut-offs, but in this case is more likely to be due to the fact that samples were taken in difficult conditions and include stressed cells. Next we discuss why n=1 is not good practice and finally highlight a “sex” bias (XIST, the X-inactive specific transcript, is differentially expressed in the extended download list) - and that the study design needs to be well powered, and balanced for sex and age.

**Figure 5:**
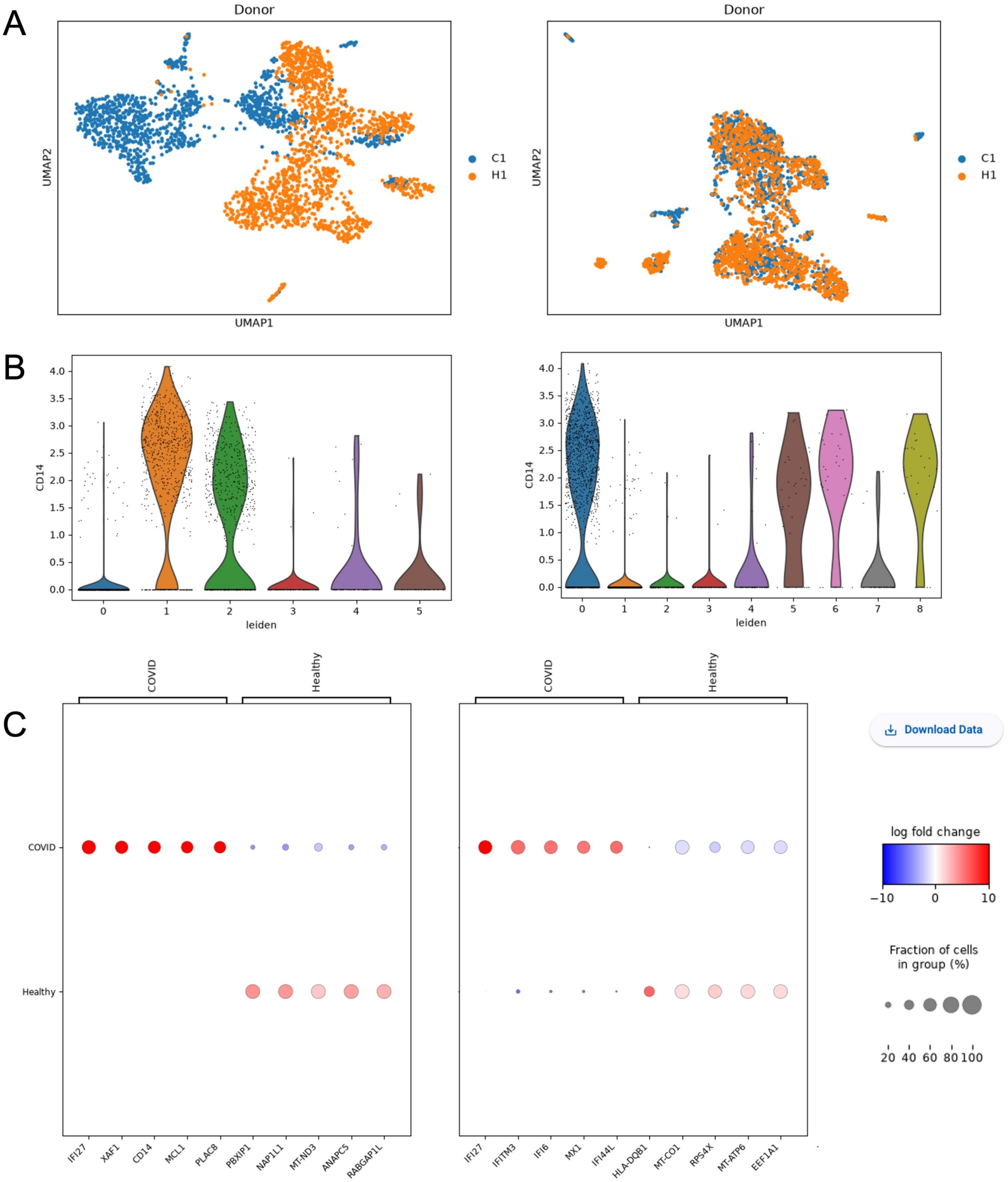
Importance of integrating scRNA-seq data from different runs. The same data, without (left) or with (right) the integration step. A: A UMAP coloured by the sample each cell is from. B: A violin plot of normalised CD14 expression split by Leiden cluster, and C: for the cluster with the highest CD14 expression (cluster 1 and 0 respectively) the top five genes for each condition sorted by descending differential expression score. The full results of the differential expression test can be downloaded for further analysis.

#### 3.2.3 Gaining independence: Malaria Cell Atlas *P. falciparum*

The final core exercise we present makes use of the Malaria Cell Atlas data. The cells in this dataset are predominantly asexual parasites undergoing the cell-cycle, so it is possible to set parameters such that the pipeline produces a circular dimension reduction (especially the UMAP but PCA is also possible). We ask students to try to find parameters that recreate the circular embedding. There are five samples, so QC must be performed on each, and integration performed. This brings together the whole pipeline again, but encourages experimentation.

### 3.3 Student Evaluation

In order to understand whether SCAMPI is a tool that improves the understanding of scRNA-Seq for novices and is a positive learning experience, we gathered feedback from students who used SCAMPI. We asked students a variety of questions, including both quantitative evaluations, and qualitative thoughts and suggestions. The survey was optional and anonymous. The questionnaire was filled in by four groups of students, totalling 56 responses.

We asked learners to rate the SCAMPI website overall, how easy to use and how fun it was, from 1-5, where 1 was worst and 5 was best (Figure 1, Table 2). Students generally reported positive experiences (more than 75% of responses for both the overall and ease of use). The “fun” rating was not as consistently high, but the first quartile was still over the neutral point of 3. When asked if they would visit SCAMPI again (yes or no), 88.7% responded yes.

**Table 2:** Summary statistics for questionnaire overview questions.

| **Question** | **Q1/Median/Q3** | **Mean** |
|---|---|---|
| How would you rate the SCAMPI web-site? (1-5) | 4.00/4.00/5.00 | 4.274 |
| Please rate how **easy** you found the web-site to use (1-5) | 4.00/4.00/5.00 | 4.113 |
| Please rate how **fun** you found using the website (1-5) | 4.00/4.00/5.00 | 4.097 |

Students were also asked to self rate their understanding of several concepts at different points of the course or workshop; answers were collected at the same time, the values are self-reported, and ranged from 1 (not at all) to 7 (very much). Timepoints were: before the lecture (T1), after the lecture but before using SCAMPI (T2), and after using SCAMPI (T3), however those were retrospective. The concepts we asked about were: a) “How well did you understand the **content** from the lecture”, b) “How well did you understand the **overall scRNA-seq analysis pipeline**”, c) “How well did you understand the **order that steps of the analysis pipeline should be completed in**” and finally d) “How well did you understand how **parameters (e.g. resolution for clustering) can affect scRNA-seq analysis results**”. Overall we see a clear trend that understanding increase for all concepts from T1-T3 and T2-T3 (see Figure 6).

**Figure 6:**
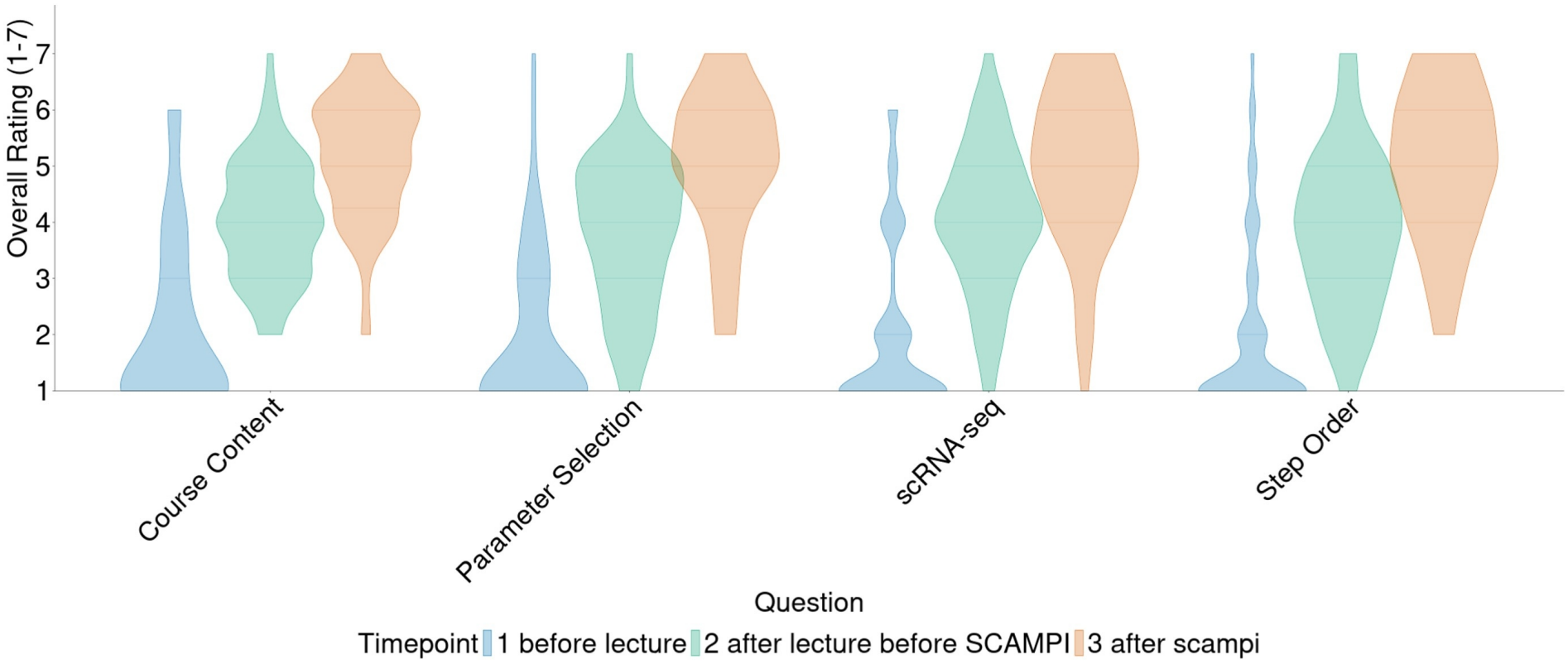
SCAMPI increases self reported student understanding of scRNA-seq data analysis. Violin plots showing the distribution of how well students rated their understanding in the questionnaire of course content, parameter selection, scRNA-seq overall and the order of operations in the pipeline from before the lecture, after the lecture, and after using SCAMPI (1 least, 7 most).

Students were offered the opportunity to share qualitative feedback with us. A common theme in the answers to “What did you especially like about SCAMPI?” was ease of use: “Easy to use interface”, “Easy to navigate”, “It’s much more easier than using R”. Responses to “Is there anything about SCAMPI that you think should be improved on?” included more guided content (“It will be good to have a SCAMPI Training/guideline”, “Not clear how to arrange the workflow when I started using it. An example would have been nice”), and run time (“Run speed”, “How the programme runs when there are a large number of users”). Much of this has been accounted for in recent improvements; the COVID example now runs in under two minutes.

## 4 Discussion

Here we present SCAMPI, a teaching tool, novel in its kind. We used it in diverse settings: undergraduate immunology courses, courses for bioinformatics masters students, and our summer school and workshops which target doctoral and postdoctoral researchers. It was run by us on-site in Ghana, Uruguay, Malaysia, and virtually in the Philippines. Whilst content is adapted to the students, (e.g., the learning outcomes for undergraduate immunologists are not the same as for masters of bioinformatics students), we have found the SCAMPI approach to be widely helpful. We have also successfully used SCAMPI in public engagement sessions, introducing final year high-school students with interest in the sciences to the possibilities of scRNA-seq.

In our survey the students report that SCAMPI is helpful for their learning. It should be noted that we don’t compare SCAMPI to other tools, but wanted to capture if students feel that they understand key concepts like the order in which steps must occur and parameter selection. Not only this, but it is an enjoyable activity, with most participants giving SCAMPI an overall rating of 4 or 5. This is important, as we see SCAMPI as an entry tool to further data science driven methods. Some students commented that they would appreciate additional resources for self-guidance. Hence we have introduced a landing page with videos to help explain the goals of the tool. Others commented on the runtime of the pipeline. We have taken steps to improve the runtime, such as building in the ability to cache stages, and scaling up the number of available threads before running new workshops. In future, the survey could be supplemented by introducing short quizzes which would evaluate knowledge rather than self-reported values which may be less objective.

By allowing students to focus on the methods and how they work together to produce useful downstream results instead of coding, we reduce the risk of cognitive overload, and increase the rate at which students can iterate through the Kolb cycle. Those students are then expected to move onto the manual implementation of the analysis through writing computer code better understand the objectives and opportunities of this form of analysis. By showing students the expected outcomes, and teaching them the theory behind it, moving on to programming skills becomes easier due to the reduced element interactivity. This reduced mental load may help reduce the anxiety experienced by students before learning to program; because this anxiety disproportionately affects women [8], we hope that SCAMPI can help to address the gender imbalance in computational biology. A limitation of the survey was that we did not collect demographic information such as gender or feelings towards programming before the course; we would address this in future iterations to ensure we can maximise the positive impact of SCAMPI.

We have evaluated SCAMPI’s impact on students and continue to address suggestions from students to improve SCAMPI for each new class. In the first iterations, the example took too long so we downsampled. Steps such as differential gene expression and cell type population annotation were missing from the blocks, and were added. As the final users of the software, the students best understand the experience of using it to learn about scRNA-seq analysis; their suggestions have helped focus our efforts on the most important improvements. SCAMPI is not a replacement for existing tools like Galaxy, Scanpy or Seurat, which provide much more flexibility and the ability to process novel data; it is intended as a learning platform. One piece of feedback we have received on numerous occasions is a request to process a student’s own data. Whilst SCAMPI could be extended to accept user data, include additional tools and provide more control over hyperparameters, these features would add to the cognitive load and make SCAMPI a less useful teaching tool. For this reason, new features in this vein are very carefully considered and only added if they improve the learning experience.

We provide SCAMPI as a robust online learning resource, which can stand alone for self-teaching or be incorporated into workshops and courses as part of a wider program of education. This means that students and researchers from across the world, including the historically underserved global south, can access high-quality scRNA-seq educational resources through a web browser.

We believe that the SCAMPI platform is suitable for learning to analyse many kinds of data. We have emphasised code reusability and extendability in our implementation, and continue to improve them. This means that new datasets and code blocks can be easily and quickly added. The application further provides the ability to configure a variety of features, which for example, could be used in future to manage which blocks are available at a given time, to further customise the experience for different students in different settings. We will continue to improve the self-learning aspect of the tool with video lectures, datasets, and exercises. Being free, server based and available online, SCAMPI can be used across the world, and particularly in the global south. By providing lecture videos, a workbook, and a number of datasets to explore, SCAMPI renders scRNA-seq analysis more accessible regardless of access to in-person workshops or research computing hardware. We also believe that SCAMPI would be of use for other disciplines where data analysis is important, but students may not be well introduced to writing computer code, and would welcome discussions with other groups interested in such an endeavour. To increase the users, currently around 500, we are currently promoting the use of SCAMPI for self-learning, through the video lectures we generated (https://scampi.bio).

## 5 Conclusions

SCAMPI is easy to integrate into existing teaching workflows, whether as a short exercise, or a more involved session. SCAMPI helps students learn about scRNA-seq data analysis, allowing students to iterate through the Kolb cycle more rapidly, and reducing the risk of cognitive overload. Those who would naturally take to data analysis benefit from a deeper understanding whereas students who would have been put off from data science may find that they do enjoy it, when introduced in this fashion. Those who still do not want to become data scientists develop the skills to become critical evaluators of the ever increasing quantity of scRNA-seq in research.

## 6 Methods

### 6.1 Software

The SCAMPI web application consists of a Single Page Application (SPA) frontend, and a webserver backend. The frontend implemented using Angular, and making use of the @angular/material package for UI elements. The backend is built in Python (3.11), includes both the webserver (Flask 3.1.2) and a configurable number of worker processes (Celery 5.5.3). See Figure A.1.

The server serves the compiled frontend, and also routes messages from client instances to worker nodes which handle execution of pipelines. The worker processes handle a single student’s pipeline at a time. Each worker is limited to one thread, reducing the risk of DOS incidents (the number of workers and threads is configurable, enabling easier scaling of the application). As the pipeline is processed, results as calculated (i.e., piecemeal) are returned to students immediately through the WebSocket connection.

To ensure a consistent set of libraries being used, SCAMPI is built using a Conda environment, built from a manifest file. This reduces the risk of unexpected behaviour on different systems. All parts of the application are validated using static code analysis tools and unit tests, which are executed before new features are added to the primary branch. Additionally, integration tests are performed on the backend. When multiple individuals were working on the application at the same time, code reviews were employed on new features. Finally, before releasing a new version of the tool to the production server, changes are first validated on a similar test server. See Figure A.2.

SCAMPI is deployed using Docker Compose. This enables us (and others) to deploy the full application on a variety of hardware, and maintains standardised software libraries for consistency. It also trivialises new deployments. Docker Compose is used to provide specific configurations across different environments, for example: the URL, number of worker threads, and the random access memory that each worker thread is permitted to consume. Whilst SCAMPI is currently only vertically scalable, little work would be needed to horizontally scale the worker threads. Addition of new datasets and blocks has been made as simple as possible.

Full details of implementation and deployment are available in the GitHub repository.

### 6.2 Analysis Blocks

The analysis blocks are primarily built on top of the Scanpy (1.11.4) library [11]. For integration, the HarmonyPy (0.0.10) implementation of Harmony is used [28, 29]. For clustering, the leidenalg implementation of the Leiden algorithm is used (0.10.2) [30]. Through Scanpy we also make use of the UMAP and t-SNE algorithms [31, 32].

### 6.3 Datasets

Datasets were loaded and processed (when relevant) using Scanpy [11] and saved as h5ad files for use by SCAMPI.

#### 6.3.1 Peripheral Blood Mononuclear Cells

The dataset was downloaded using Scanpy and used as is: sc.datasets.pbmc3k().

#### 6.3.2 Malaria Cell Atlas P. falciparum

FastQ files were downloaded from the European Nucleotide Archive (EMBL ENA) accession PRJEB58790 [3]. The *P. falciparum* 3D7 genome and annotations [33] were downloaded from PlasmoDB Release 68 (PlasmoDB-68_Pfalciparum3D7_Genome.fasta, PlasmoDB-68_Pfalciparum3D7.gff) [34]. The annotations were converted to GTF format using AGAT [35]. The raw reads were then counted sample by sample with CellRanger 7.2.0 (10X Genomics). The samples were then concatenated and randomly subset to 10,000 cells.

#### 6.3.3 COVID19 PBMCs

Data from Wilk et al. 2020 was downloaded from GEO (GSE150728) [25]. The RDS files: “Covid_555_1” and “HC_HIP002” were loaded using R and the exonic count matrices for both samples were extracted. Count matrices for both samples were loaded using Scanpy [11]. For each sample, 8000 cells were randomly subsampled and genes detected in fewer than 15 cells were discarded. The two samples were then concatenated and cells with fewer than 350 genes expressed were discarded.

#### 6.3.4 Unfiltered PBMCs

The count data was downloaded from 10X Genomics (https://cf.10xgenomics.com/samples/cell-exp/2.1.0/pbmc4k/pbmc4k_raw_gene_bc_matrices.tar.gz), and was subset to 400,000 cells.

#### 6.3.5 S. mansoni Miracidia

Unfiltered count matrices were shared by the research group who generated them [26]. All four samples were concatenated and then the combined object was subset to 20% original size.

### 6.4 Figures

To generate Figure 4, the Unfiltered PBMCs dataset was used in SCAMPI with the following blocks (parameters given where non-defaults used):

- Load Data
- Basic Filtering (Minimum Genes Per Cell: 50)
- Quality Control Filtering (block included only for “tuned” examples. Sample: Sample 1, Minimum Unique Genes Per Cell: 300, Maximum Unique Genes Per Cell: 2500, Maximum % Mitochondrial Genes: 7)
- Quality Control Plots
- Identify Highly Variable Genes
- Principal Component Analysis
- Clustering (Non-defaults only used for “tuned” examples. Number of Principal Components: 15, Clustering Resolution: 0.15)
- Run UMAP
- Marker Genes (Number of genes: 2)

To generate Figure 5, the COVID19 PBMC dataset was used in SCAMPI with the following blocks (parameters given where non-defaults used):

- Load Data
- Basic Filtering
- Quality Control Filtering (Sample: C1, Minimum Unique Genes Per Cell: 700, Maximum Unique Genes Per Cell: 3000, Maximum % Mitochondrial Genes: 14)
- Quality Control Filtering (Sample: H1, Minimum Unique Genes Per Cell: 700, Maximum Unique Genes Per Cell: 3000, Maximum % Mitochondrial Genes: 18)
- Identify Highly Variable Genes
- Principal Component Analysis
- Integration (not included for unintegrated example, included for integrated example)
- Clustering (Number of Principal Components: 21, Clustering Resolution: 0.1)
- Run UMAP
- Plot Dimension Reduction (Color By: Donor, Reduction: UMAP)
- Violin Plot (Value: CD14)
- Differential Expression (Cluster: the cluster with highest CD14 expression, for integrated=0, for unintegrated=1, Condition: Condition)

### 6.5 Questionnaire

The questionnaire was distributed through Microsoft Forms. At the end of the workshop or lab when students used SCAMPI, they were asked to share anonymous feedback by following a link to the online form. See Additional file 1 for the questionnaire template.

## Supporting information

Supplemental File 1 - SCAMPI Feedback Survey -TEMPLATE

## 7 Declarations

### 7.1 Availability of data and materials

For the scRNA-Seq data, see methods and Table 1.

The source code of SCAMPI is available on GitHub under the GPLv3 license.

### 7.2 Authors’ Contributions

**A.M.**: Conceptualization, Data curation, Formal analysis, Investigation, Methodology, Project administration, Software, Visualization, Writing - original draft **R.B.**: Software, Writing - review & editing **T.D.O.**: Conceptualization, Funding acquisition, Resources, Supervision, Writing - review & editing

### 7.3 Acknowledgments

We would like to thank: Olympia Hardy for the help text annotations, and the participants of our courses who donated their time to fill in the feedback questionnaire.

### 7.4 Ethics approval and consent to participate

This study received approval from the University of Glasgow College of Medical Veterinary and Life Sciences Ethics Committee, application number: 200250008. All participants gave informed consent to partake in the study.

### 7.5 Competing interests

A.M. receives funding from Unilever.

### 7.6 Funding

**A.M.** was funded by the Biotechnology and Biological Sciences Research Council CASE studentship [BB/X511389/1] and Unilever. **T.D.O.** was supported by the Wellcome Trust [104111/Z/14/Z&A, 225254/Z/22/Z] and the ExposUM Institute of the University of Montpellier [grants ANR-21-EXES-0005 and Occitanie Region].

## Appendix A Supplemental

**Figure A.1:**
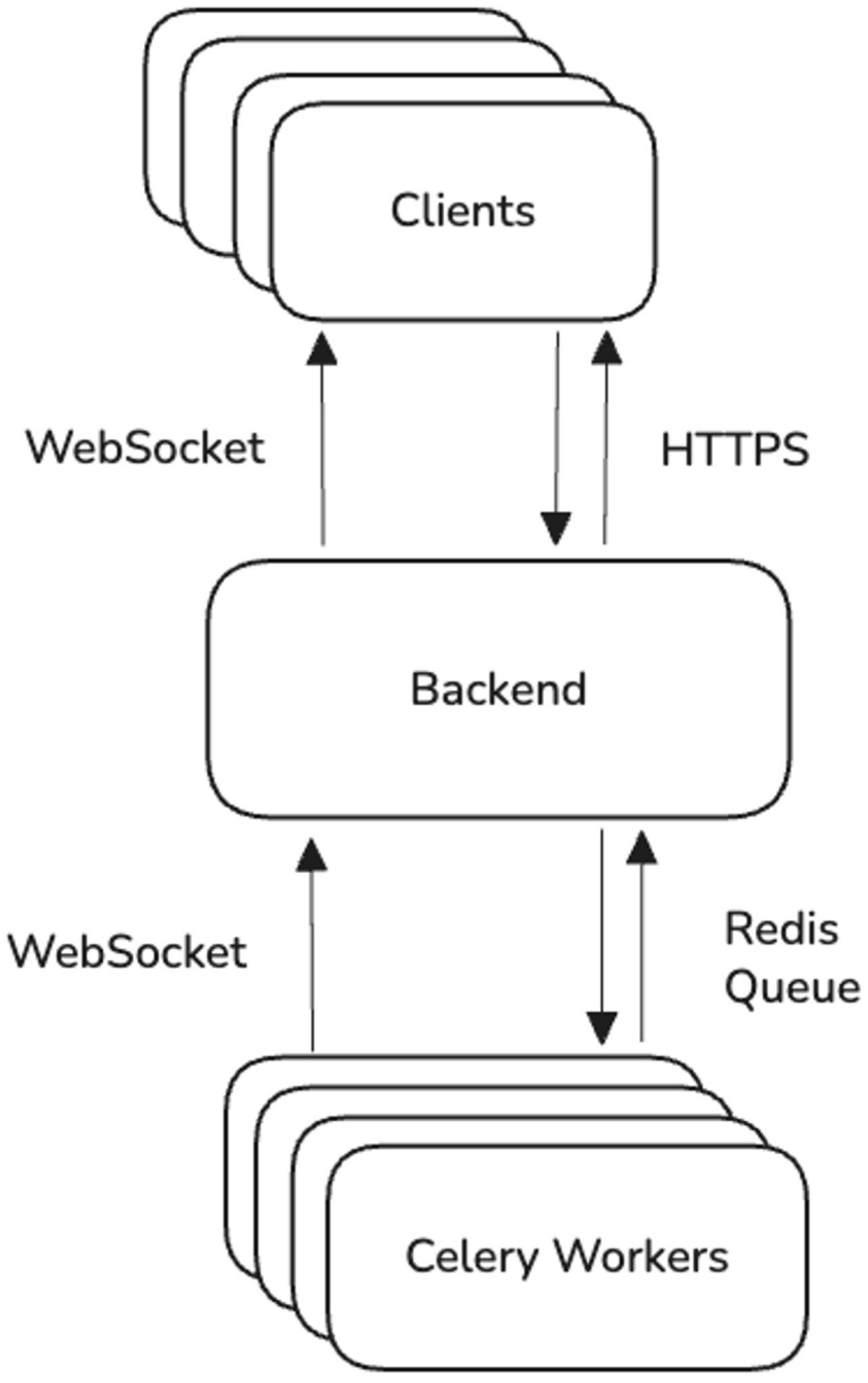
SCAMPI component architecture.

**Figure A.2:**
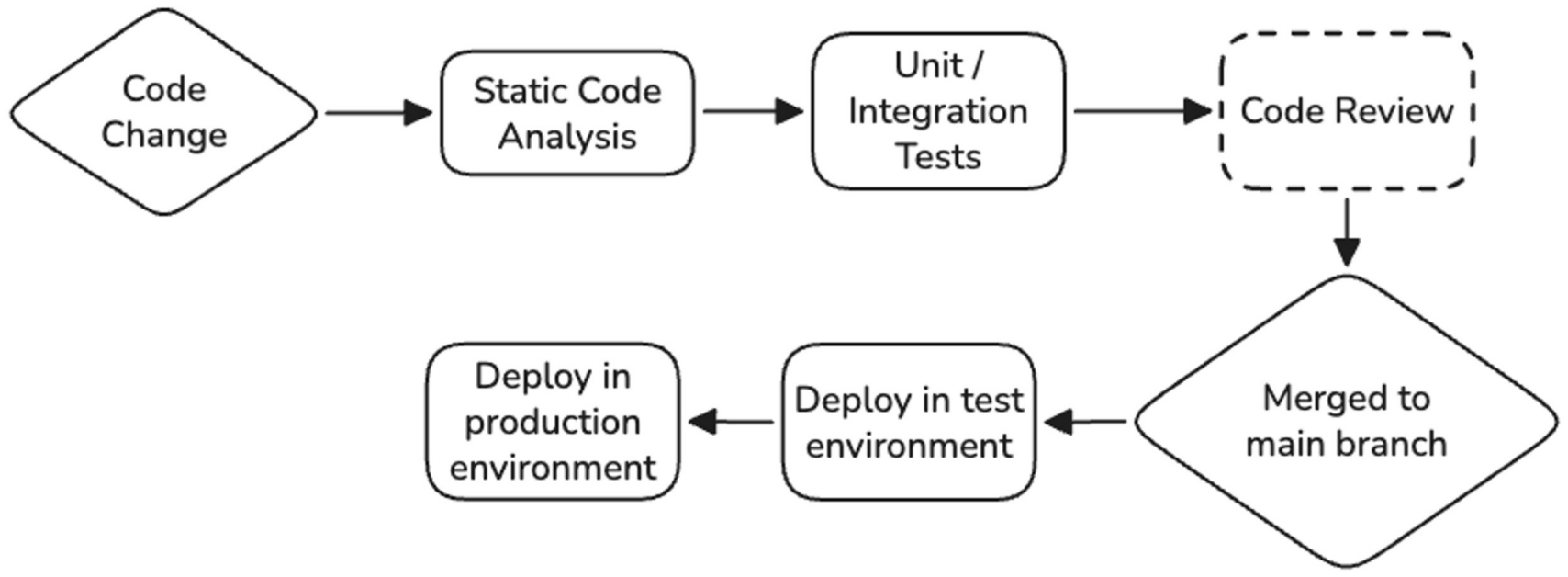
SCAMPI code contribution process.

## Appendix B Additional Files

### B.1 Additional file 1

**Filename:** SCAMPI Feedback Survey -TEMPLATE.pdf

**Format:** PDF

**Description:** The SCAMPI feedback survey.

## Notes

https://github.com/sii-scRNA-Seq/Visual-Bioinformatics

https://scampi.bio

