## Supplemental File 1 - SCAMPI Feedback Survey -TEMPLATE for "SCAMPI: Single-cell Analysis Methods Presented Interactively enable abstraction for improved conceptual understanding of single-cell transcriptomics"

Thank you for your participation. The purpose of this **optional** and **anonymous** questionnaire is to collect your feedback, which will help us improve SCAMPI in the future, and evaluate the website. No personal information will be collected.

Aggregated statistics may be used for research purposes (including in academic papers, presentations, or in the PhD thesis of Andrew McCluskey). By submitting your answers to the survey, you are confirming that you agree to these uses of the data. As all results are anonymous, we cannot remove responses after submission.

This project has been evaluated and approved by the University of Glasgow College of Medical, Veterinary and Life Sciences Ethics Committee (reference 200250008).
For more information, please see our Participant Information document:
https://gla-my.sharepoint.com/:w:/g/personal/2117532m_student_gla_ac_uk/EW4qcPuqCc9ImazO10EtAkIB5BI43UzB5mb--m_swLNKDg?e=4PVnlt

* Required

1. How would you rate the SCAMPI website? *

☆ ☆ ☆ ☆ ☆

2. Please rate how **easy** you found the website to use: *

| 1 | 2 | 3 | 4 | 5 |
|---|---|---|---|---|

3. Please rate how **fun** you found using the website: *

| 1 | 2 | 3 | 4 | 5 |
|---|---|---|---|---|

4. Will you revisit the SCAMPI website in the future? *

○ No

○ Yes

5. How well did you understand the **content** from the lecture: *

| | Not at all | 2 | 3 | Neutral | 5 | 6 | Completely |
|---|---|---|---|---|---|---|---|
| Before the lecture | ○ | ○ | ○ | ○ | ○ | ○ | ○ |
| After the lecture, before using SCAMPI | ○ | ○ | ○ | ○ | ○ | ○ | ○ |
| After using SCAMPI | ○ | ○ | ○ | ○ | ○ | ○ | ○ |

6. How well did you understand the **overall scRNA-seq analysis pipeline**: *

| | Not at all | 2 | 3 | Neutral | 5 | 6 | Very much |
|---|---|---|---|---|---|---|---|
| Before the lecture | ○ | ○ | ○ | ○ | ○ | ○ | ○ |
| After the lecture, before using SCAMPI | ○ | ○ | ○ | ○ | ○ | ○ | ○ |
| After using SCAMPI | ○ | ○ | ○ | ○ | ○ | ○ | ○ |

7. How well did you understand the **order that steps of the analysis pipeline should be completed in**: *

| | Not at all | 2 | 3 | Neutral | 5 | 6 | Very much |
|---|---|---|---|---|---|---|---|
| Before the lecture | ○ | ○ | ○ | ○ | ○ | ○ | ○ |
| After the lecture, before using SCAMPI | ○ | ○ | ○ | ○ | ○ | ○ | ○ |
| After using SCAMPI | ○ | ○ | ○ | ○ | ○ | ○ | ○ |

8. How well did you understand how **parameters (e.g. resolution for clustering) can affect scRNA-seq analysis results**: *

| | Not at all | 2 | 3 | Neutral | 5 | 6 | Very much |
|---|---|---|---|---|---|---|---|
| Before the lecture | ○ | ○ | ○ | ○ | ○ | ○ | ○ |
| After the lecture, before using SCAMPI | ○ | ○ | ○ | ○ | ○ | ○ | ○ |
| After using SCAMPI | ○ | ○ | ○ | ○ | ○ | ○ | ○ |

9. How much did you learn from each dataset? *

| | Did Not Use | Nothing | 2 | Neutral | 4 | Lots |
|---|---|---|---|---|---|---|
| Peripheral Blood Mononuclear Cells | ○ | ○ | ○ | ○ | ○ | ○ |
| Malaria Cell Atlas *P. falciparum* | ○ | ○ | ○ | ○ | ○ | ○ |
| COVID19 PBMCs | ○ | ○ | ○ | ○ | ○ | ○ |
| Unfiltered PBMCs | ○ | ○ | ○ | ○ | ○ | ○ |
| *S. mansoni* Miracidia | ○ | ○ | ○ | ○ | ○ | ○ |

10. What did you especially like about SCAMPI?

11. Is there anything about SCAMPI that you think should be improved on?

12. Any other feedback:

---

This content is neither created nor endorsed by Microsoft. The data you submit will be sent to the form owner.

Microsoft Forms
